# Gaze to a live digital self-image in a mirror-habituated macaque: longitudinal case study with and without touch, compared with a recorded self-image

**DOI:** 10.64898/2026.12.02.770067

**Authors:** Rafael Bretas, Banty Tia, Atsushi Iriki

## Abstract

Scoring mirror self-recognition as present or absent hides how an animal comes to use its image. Over a series of 111 recording days, a Japanese macaque that had passed informal glass-mirror mark tests saw a live, real-size digital image of himself. Controls removed either the body (a gray screen) or, on 13 mid-series days, the coupling between movement and image (a recorded video of himself). The live image drew more gaze than the gray screen and, compared with the video, more to the hands and upper body, consistent with the coupling guiding his gaze. Across the series, face looking fell early, and looking at the hands and body, visible to him only through the display, rose mostly after a break in recordings that included glass-mirror training, while his movement did not increase. Without touch, gaze was detected less often over time. When an experimenter touched him, gaze was detected increasingly often, and more of it fell close to the body or the touching hand. Familiarity, touch and glass-mirror experience accumulated together and cannot be separated. Followed across days rather than scored once, gaze traces a self-image coming into use, with movement and touch possibly drawing attention to the body.

## Introduction

The study of mirror self-recognition (MSR) is complicated by the appearance of insight-like learning, in which MSR seems to arrive suddenly and is then treated as either present or absent. This framing has been natural for humans, some great apes, and, more controversially, for a few other mammal and bird species (Gallup, 1970; Amsterdam, 1972; Reiss and Marino, 2001; Plotnik et al., 2006; Prior et al., 2008). This idea has encouraged the view that MSR is an innate competence that a species either possesses or does not.

Macaque monkeys, by contrast, typically do not develop MSR spontaneously: a crab-eating macaque given 2400 hours with a mirror showed no self-directed behavior (Gallup, 1977), and a later review found no compelling evidence of MSR in monkeys (Anderson and Gallup, 2015). Despite that, they can acquire self-directed mirror use after visual-somatosensory training (Chang et al., 2015), visual-proprioceptive training (Chang et al., 2017), or habituation in which an experimenter touches the animal and moves its limbs in front of a mirror without rewarding self-directed behavior (Bretas et al., 2021), although whether such training reveals a latent capacity or teaches a new skill is debated (Huttunen et al., 2017).

Training therefore remains the better-established route in macaques. However, less studied is the *process* by which an animal that already has the sensory and motor apparatus for self-directed looking comes to use a particular image of itself. Zhang et al. (2025) recently showed that macaques already trained for glass-mirror MSR still needed a few minutes of exploration before they used a third-person video of their own back, which is the same process question on a different video geometry.

Given the all-or-none framing of MSR, most work has asked which developmental or neural factors make it possible: visual acuity, a sufficiently multimodal body map, and so on. Those may well be prerequisites, but they do not describe the behavioral sequence of acquisition once the prerequisites are in place. In the present case study we try to follow that sequence in a controlled sensorimotor setting in which a real-size, live image of the animal on a digital display takes the place of the mirror, with a gray screen and a video recording of the same animal as controls. We examine three interacting routes into the bodily self in MSR, each introduced below: **motor contingency** (the sense of agency), **gaze** toward the self, and **somatosensation** (visuo-tactile matching, or *seeing the touch one feels*).

### Motor contingency

Motor contingency in this case is the perception of the causal relationship between the visual motion of a body and one’s own commanded movement (Bahrick and Watson, 1985; Mitchell, 1993; Gallagher, 2000). A glass mirror supplies that contingency with zero delay, while a digital image does not. In the present setup the live image on the display was delayed by about 375 ms relative to a glass mirror, owing to the limits of the digital pipeline, while the “video”, a recording of the same animal from an earlier session, removed contingency altogether.

While the animal had passed informal mark tests with a glass mirror, his use of the digital image was less clear and less stable. The delay could be one reason, among others (such as image quality and brightness). However, delays longer than the one used here still permit mark-directed behavior in older children and in some chimpanzees: 4-year-olds with a 3-minute video delay (Povinelli et al., 1996), 3-year-olds with a 1-s delay (Miyazaki and Hiraki, 2006), and three of five chimpanzees with delays of up to 4 s (Hirata et al., 2017). Younger children did not remove the mark at the longer delays in these studies (Povinelli et al., 1996; Miyazaki and Hiraki, 2006), so a delay can matter for an animal that is still learning. Linking a felt touch to its sight is more sensitive still: in humans the rubber-hand illusion is strongest with visuo-tactile delays below about 300 ms and weaker, though still present, at 500 ms (Shimada et al., 2009), so the delay used here is not negligible.

A video image of the body can also be treated as part of the self. In macaques, bimodal intraparietal neurons code a video image of the animal’s own hand as an extension of the self (Iriki et al., 2001), and in a video analog of the rubber-hand illusion, visual-proprioceptive mismatch is linked to premotor activity (Fang et al., 2019). In humans, stroking seen on a video of one’s own back shifts bodily self-consciousness when it is synchronous with the felt stroking, and much less when it is not (Lenggenhager et al., 2007).

These findings suggest that a video image can serve as a self-image when it corresponds to the real body in time and space, while latency and image geometry can degrade that correspondence. In our setup the live image was delayed, and the animal’s gaze could never meet the gaze of his on-screen image, given the camera position. We therefore treat the digital image as an imperfect stand-in for a mirror, neither a transparent substitute for a glass mirror nor, by itself, an indicator of MSR. To test whether the visual feedback from one’s own movement is linked to self-directed looking, we tracked whole-body movement with DeepLabCut (Mathis et al., 2018) as the animal moved in front of the display, and asked whether gaze goes toward the parts of the body that are moving.

### Gaze

A second route into the bodily self is gaze. Directing gaze toward the self-image can be a continuous, non-verbal index of self-directed attention, without requiring a binary mark-test pass. However, face looking is ambiguous: a primate face on a screen is a potent social stimulus whether or not it is recognized as oneself. Looking at body parts that cannot be inspected directly, such as one’s own back, the inside of the mouth, or the top of the head, is a stronger candidate for instrumental use of the image than face looking is. In Bretas et al. (2021), an opaque plate blocked a mirror-habituated macaque’s direct view of its body, so that objects or the experimenter’s hand approaching a body site could be seen only in the mirror, and neurons in secondary somatosensory cortex (SII) with visual receptive fields near the body kept responding to the objects or hand. Similarly, in our setup, an opaque neck-plate blocked the animal’s view of his own trunk and limbs, so most of the body could not be inspected directly.

### Somatosensation

The third route into the bodily self is visuo-tactile matching: connecting a felt touch with the sight of that touch on the body. In the same single-unit study, SII neurons responded to visual as well as tactile events, and some distinguished self-related from non-self-related touch (Bretas et al., 2021). Visual responses had also been reported earlier in the macaque SII (Hihara et al., 2015), and the SII has been proposed to hold a body-in-the-world map that combines tactile with visual and vestibular information, not only a simple body map (Bretas et al., 2020). In humans, the SII and the parietal ventral area (PV) respond both to felt touch and to the sight of touch (Keysers et al., 2004). If the SII (and related parietal circuits) bind vision of the body to somatosensation, then an animal that is using a self-image should look at the touched site in the display when that touch can be seen through the display.

Visuo-tactile matching also sits within a wider self/other network: the medial prefrontal cortex carries a complementary self/other code (Isoda, 2021), including activity that can change when a partner is filmed rather than physically present (Ninomiya and Isoda, 2024). Oka and Isoda (2026) describe bodily self-recognition as an inference over three cues (appearance, contingency, and perspective) and note that macaque behavioral assays make it hard to link single-unit “self” activity to subjective recognition. The controls used here modify two of the three cues. Appearance is varied by the gray screen (no body) against the live or video image, and contingency by the live mirror against the video, which keeps the visible body constant while removing the real-time coupling. Perspective is not varied: the camera viewpoint was fixed. We predict that while the live image of the body is visible, gaze should more often be detected on a body location during touch than without touch, and this visuo-tactile looking should change with experience of the digital image (hypotheses below).

### This study

We analyzed gaze, visuo-tactile looking, and body movement in a single male Japanese macaque that had passed informal mark-test variants with a glass mirror. For this experiment he was then shown a 1:1-scale live image of himself on a display in place of the mirror. The design has two parts with different reach. Live-mirror and gray-screen trials alternated on most of the 101 live-mirror days, so looking at the live image can be followed across the series. Recorded video, the control for contingency, was shown only on 13 days in the middle of the series (live-mirror days 44–59), so the effect of contingency can be measured only at that stage. Conditions, trial types, trials and sessions are defined in Methods (Conditions and trial types).

The study was exploratory: the predictions below were not pre-registered. The analyses that test them were planned, but the specific statistical tests were not fixed in advance. Analyses added after the main results were known are listed in the supplementary material (Statistics). If a contingency between the felt body and its image develops, we expected four things. (1) *Sustained attention*: attention to the image should be sustained or grow over the recording days instead of fading as the image becomes familiar.

Because no contingency control ran across the whole series, a change across days can show how looking developed but not whether contingency drove it. (2) *Gaze follows movement*: gaze should go more often to the body parts that move more than to the parts that stay still, because the moving parts are where the image answers to the animal’s own action. (3) Live-video divergence: on the days with video trials, attention to the self should differ between the live-mirror and video trial types. Because these days covered only part of the series, a difference in change across days could be examined only within that window. (4) *Touch-linked looking*: if looking supplies visual input for a felt touch, gaze should more often be detected on the body in the touch condition than in the no-touch condition, and this should change with experience of the digital image. A gain in face-center looking alone would not fit these ideas, because a face on a screen is a social stimulus whether or not it is recognized as the self. Body movement was also analyzed for two reasons: to relate gaze to the movement of body parts, and as a control for arousal, because a movement difference between trial types could change gaze without any self-directed attention.

## Methods

### Subject and ethics

One male Japanese macaque (*Macaca fuscata*, 8.2 kg, 7 years old at the start of the recordings; a different animal from the one in Bretas et al., 2021) sat in a primate chair with an open front that permitted a full frontal view of the body on the display. In all analyzed sessions the head was free. Apart from the primate chair, only the neck-plate restricted his movement. The chair further held the subject by the waist, so hips and crotch could not move freely, but legs and feet were clearly visible, and he could move them out of the chair. Water was available ad libitum. Food intake was monitored, and he received his full daily amount every day: the food rewards given on recording days were part of that amount. All procedures were conducted with the approval of the RIKEN Animal Experimental Committee (approval number A2018-05-8) and in strict accordance with the National Institutes of Health Guide for the Care and Use of Laboratory Animals.

### Digital-mirror apparatus

A 65-inch, 4K-resolution display was positioned vertically at the same height as the subject, with a 4K camera located above the display. In live-mirror trials, the camera image was streamed to the display with a delay of about 375 ms. The delay, measured by filming a running digital stopwatch together with its live image on the display, varied slightly around this value. Gaze samples were matched to the frame shown on the display at that moment, so the analysis did not need to compensate for the delay. The image was flipped left to right, akin to a glass mirror, in both live-mirror and video trials. The animal always saw the full-resolution 4K image, while the recordings were scaled down only for analysis. The animal’s image was calibrated to 1:1 scale: the body on the display had the same size as the real body. A wide, opaque neck-plate surrounded the neck horizontally, blocking direct view of the animal’s own body and of the experimenter’s hands so that his own body could be seen only through the display (Figure 1A). The live mirror therefore differed from a glass mirror in four ways: the delay, a viewpoint fixed above the display without motion parallax, no possibility of meeting his own gaze, and the image quality and brightness of the display.

**Figure 1.**
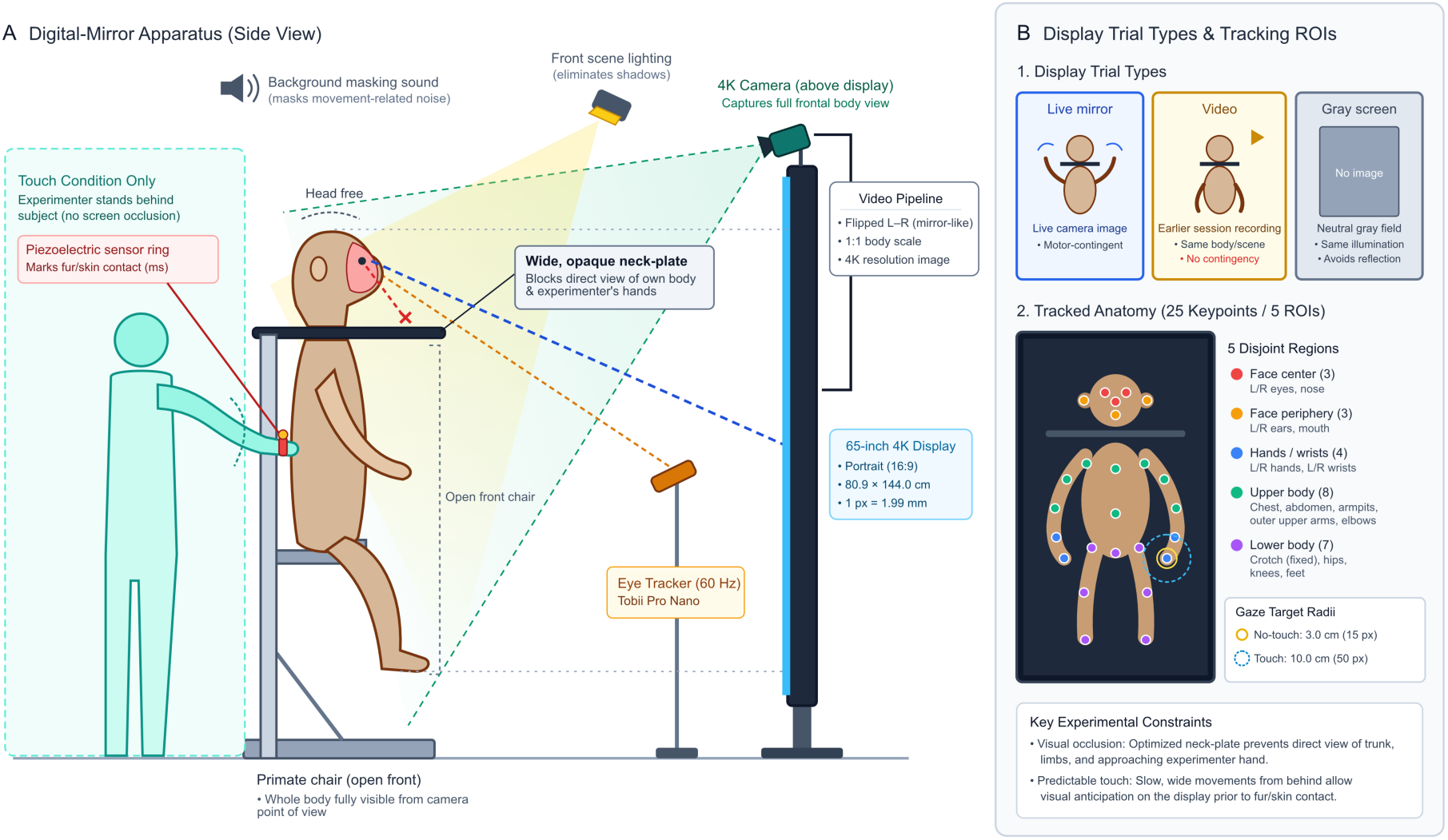
Experimental setup and trial types. **A**, Digital-mirror apparatus, side view. The animal sat in a primate chair with an open front. A wide, opaque neck-plate blocked direct view of his trunk and limbs and of the experimenter’s hands. A 65-inch 4K display in portrait (image area 80.9 × 144.0 cm) stood at the animal’s height, and a 4K camera above it fed the display. Live-mirror trials showed the camera image with about 375 ms latency, flipped left to right and at 1:1 body scale. An eye tracker (Tobii Pro Nano, 60 Hz) on a stand in front of the display recorded gaze, and frontal lighting and a masking sound limited shadows and movement noise. In the touch condition, the experimenter stood behind the animal and wore a piezoelectric ring that marked contact. **B**, The three trial types. Live-mirror and gray-screen trials occurred in both conditions. Video trials occurred only in the no-touch condition. The 25 tracked keypoints are grouped into five regions of interest (ROIs; face center, face periphery, hands/wrists, upper body, lower body), and gaze windows were 3.0 cm in the no-touch condition and 10.0 cm in the touch condition.

In gray-screen trials, the self-image was replaced with a neutral gray field chosen to keep average scene illumination similar to the live mirror while avoiding the specular reflections that would otherwise appear on a fully black display.

The display was about 120 cm from the animal’s eyes and the eye tracker about 80 cm, within the tracker’s specified operating distance of 45–85 cm. Both distances are estimates. Because the display was larger than the tracker’s specified screen size, the tracker was set to a virtual display area within its specification, and this area was calibrated on the display after calibration training. Calibration used five targets (the four corners and the center of the calibrated area) and the eye-tracker manufacturer’s SDK calibration routine, which applies a calibration only when the data from both eyes are sufficient to compute it and otherwise returns a failure. Calibration was confirmed to be successful, and the calibrated area was drawn as a white frame on the recorded videos (never shown to the animal) to confirm that tracked gaze points fell within it. The calibrated area covered the whole image of the animal, with a margin for gaze toward the experimenter’s approaching hand in touch sessions and toward his own reaching movements.

### Prior glass-mirror habituation

The subject was habituated to his own image with glass mirrors from about three years of age. Habituation included passive mirror viewing (a large mirror in the home cage) and active sessions, in which the experimenter lightly touched the animal in front of a mirror while he sat in the primate chair, as in the present experiment, and the animal performed tasks that used the mirror as a tool (for example, finding hidden rewards visible only in the mirror). Self-recognition with the glass mirror was checked with two mark-test variants. In the first, small colored stickers were attached to the fur and the mirror was shown 10 min later. He passed if he did not touch the marks during those 10 min but reached for or removed all or most of them soon after seeing the mirror. In later sessions, marshmallows served as marks and were then coated with bitter-tasting denatonium benzoate, so that finding a mark was not rewarded. Stickers were still used in some sessions, with similar results. In the second, a laser spot was first shown near him, where he could touch it directly, and then on his own body, where he could see it only through the mirror. He passed if he then touched his own body at the spot or, when the spot fell on a hand held below the neck-plate, if he raised that hand above the plate to inspect it directly after seeing the spot on it in the mirror. These tests were run informally during habituation and were not recorded, so we report them as the experimenters’ observations. The recordings analyzed here began after he had passed them with a glass mirror, but before he was habituated to the digital image.

### Conditions and trial types

Four terms are kept apart. A condition is the task: touch or no-touch. A trial type is what was on the screen: live mirror, gray screen, or video. A trial is one period of a single trial type within a session. A session is one uninterrupted recording, typically 8–15 minutes, run under one condition. Within a session, live-mirror and gray-screen trials alternated. The switches followed no fixed schedule. Video trials were shown only in separate no-touch sessions, where the video played throughout.

#### Conditions

##### No-touch condition

The animal watched the display. No contact was delivered, and the experimenter was out of view. All three trial types occurred.

##### Touch condition

The experimenter touched the animal so that a felt touch could be paired with its sight. The touch condition used only live-mirror and gray-screen trials, never video.

#### Trial types

##### Live mirror

The live camera image of the animal, shown in sessions of either condition.

##### Gray screen

A uniform gray field without an image.

##### Video

A recording of the same animal from an earlier no-touch session.

In summary, the live mirror supplies an image of the body with a coupling between movement and image, delayed by about 375 ms. The gray screen removes the image. The video keeps the image, its identity, and the scene but removes the motor and sensory coupling. Two terms are used in a narrow sense: all samples are all labeled samples of a trial type on a day, including those with no gaze detected or outside criteria, and exposure is only that count, used as the model offset. Experience with the digital image is counted in live-mirror days.

The two conditions were run in overlapping calendar windows, and both could occur on the same day. Gray-screen and video trials were each compared with live-mirror trials, never with each other. Touch-series days 1–4 preceded the first no-touch session, and the other 25 touch-series days fell within live-mirror days 3–8, 27–47, 60 and 74–77. The video sessions fell within live-mirror days 44–59. Live-mirror days were not consecutive, and breaks between recordings are marked in Figure 2. One break, after live-mirror day 61, included eight days of glass-mirror training without recordings. During this training, the animal was touched while sitting in front of a glass mirror, the mirror was moved closer to and farther from him, and food rewards were given occasionally, at pseudorandom times unrelated to his responses to the mirror, to keep him willing to stay in the setting. Of 121 recording days, 10 head-fixed days were excluded (supplementary material, Detailed methods), leaving 111 analyzed days: 101 live-mirror days, on 23 of which touch sessions were also run, 6 days with touch sessions only (touch-series days 1–4 and two later days), and 4 days with gray-screen sessions only (2 no-touch days within the series and 2 days after the touch series). In total there were 216 no-touch sessions (51.3 h, including 20 head-fixed sessions that were excluded; supplementary material, Detailed methods), with 25.4 h of live-mirror and 21.7 h of head-free gray-screen trials before scrubbing; 43 touch sessions (6.2 h); and 14 video sessions on 13 days (2.7 h). Median session lengths were 11.4 min in no-touch sessions, 8.4 min in touch sessions and 11.4 min in video sessions. Informal mark tests on the digital image were also run by the experimenter, 56 times at irregular intervals during the recording period. They were not structured or scored and are reported only as observations (Discussion).

**Figure 2.**
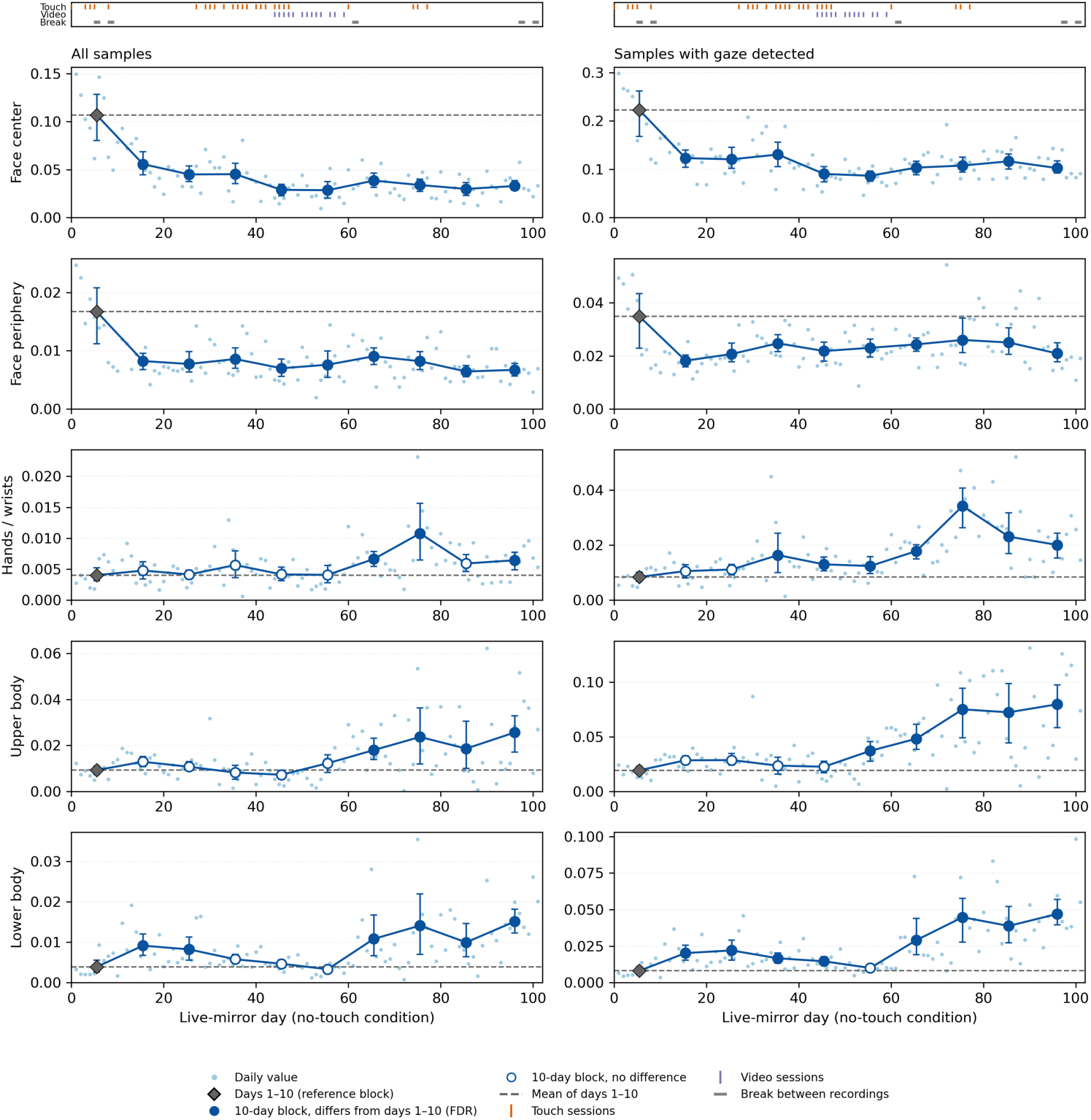
Gaze on five body regions across the 101 live-mirror days (no-touch condition). Left column, share of all samples. Right column, share of samples with gaze detected. Light dots are daily values. Large symbols are pooled 10-day blocks (the last block is days 91–101) with 95% bootstrap confidence intervals over the days of each block. The gray diamond is the reference block (days 1–10) and the dashed line its mean. Filled circles mark blocks that differ from the reference block (quasi-Poisson regression, FDR across all block contrasts of a column), open circles blocks that do not. The strip above each column marks live-mirror days with touch sessions and with video sessions, and breaks between recordings. Touch-series days 1–4, which preceded live-mirror day 1, are drawn at day 0.

In the touch condition, the experimenter lightly touched the animal with wide, consistent arm and hand movements that were easy to see on the display. Touches went to the front and sides of the body, never the back, so they were always visible on the display, and a hand approaching the head could also be seen directly, above the neck-plate. The experimenter chose the touched sites pseudorandomly, keeping the number of touches at each site roughly balanced. A live-mirror touch session contained a median of 138 touches (range 43–269). The experimenter stood behind the animal so as not to occlude the self-image and to avoid indicating where the stimulation came from. Regular, slow movements made the upcoming contact predictable from the display before skin or fur was reached. The experimenter wore a custom ring equipped with a piezoelectric sensor that marked contact with millisecond accuracy: the sensor was sensitive enough to trigger while still in the fur, before firm skin contact. A background sound masked movement-related noise so that the animal could not predict where touch was coming from by sound direction. Scene lighting came from the front of the animal so that neither the experimenter’s nor the animal’s own motion cast informative shadows. Under those constraints, the display was the only source of visual information about the approaching hand and the contacted body site, except for touches to the head. Food rewards (pellets, fresh fruit, candies) were given between recordings, not during them, and never depended on where the animal looked, except during eye-tracker calibration training, in which he was trained to look at the calibration markers.

In video trials, excerpts of recordings of the same animal from earlier no-touch sessions were displayed. Eight of the 14 video sessions showed a recording from live-mirror day 8, five from day 52 and one from day 56, and video sessions alternated with the same day’s live-mirror sessions. The gaze comparison between video and live-mirror trials was matched by recording day and used the live-mirror trials of that day’s no-touch sessions. Gaze was scored against the body-part positions tracked in the displayed recording, so the targets followed the body the animal saw. Some excerpts came from gray-screen trials of the source recording. They still showed the animal, so all video-trial samples were analyzed (13 days, each with a video session and no-touch sessions with live-mirror trials, all within live-mirror days 44–59). The movement comparison is described in Results.

### Behavioral quantification

Gaze was tracked continuously with an eye tracker (supplementary material, Detailed methods), and each sample was labeled with the nearest target within 3.0 cm on the display in the no-touch condition, including its video trials, or within 10.0 cm in the touch condition. Because the image was real-size, these distances are also distances on the body. A target could be an individual body part or the experimenter’s hands. We also monitored when gaze fell within the display but too far from any target (outside criteria) and when the tracker returned no gaze point within the calibrated area (no gaze detected). No gaze is detected when the animal looks away from the display, turns his head, moves fast, or blinks or closes his eyes. The data do not separate these causes. The analyses asked how often gaze landed on each of five body regions of interest. These regions of interest were defined by anatomical classification and area (Figure 1B). Under the gray screen no image was shown, and the gaze targets were placed at the animal’s current body-part positions, where they would have appeared under the live mirror, so that gaze could be assigned to the same targets for comparison only.

Primary anatomical inference used a disjoint five-region partition of the 25 body keypoints tracked with DeepLabCut in the recorded video (supplementary material, Detailed methods): face center (left eye, right eye, nose); face periphery (left ear, right ear, mouth); hands/wrists (left and right hand, left and right wrist); upper body (chest, abdomen, armpits, outer upper arms, elbows); lower body (crotch, hip joints, knees, feet).

Gaze on a region was expressed as a rate: the samples labeled with the region divided by all samples of that trial type on that day (the exposure), including samples with no gaze detected or outside criteria. Gaze samples within 8 s of a switch between live-mirror and gray-screen trials were excluded (transition scrub). The scrub was applied to gaze only. For movement it would have removed 0.45% of the valid frames, and a brief test with those frames removed did not change the significance of any result. Body movement was measured as path length: the displacement of each keypoint between consecutive video frames in which it was tracked, summed over the keypoints of a region and divided by the number of such frame pairs (gap-aware path length; supplementary material, Detailed methods). Days are numbered in order across the 101 days with live-mirror trials in the no-touch condition (live-mirror days 1–101), and the 29 days with live-mirror trials in the touch condition are numbered separately (touch-series days 1–29).

In the touch condition, two outcomes were computed for each touch frame. The missing-gaze rate is the share of touch frames in which no gaze sample was labeled on any target (frames labeled no gaze detected or outside criteria), so that a lower rate means gaze was more often detected on a labeled target, a body part or the experimenter’s hand, while the animal was touched. The mean gaze-touch distance is the mean distance between the gaze position and the touched site, which is the tracked keypoint of the touched body part, computed on the touch frames in which gaze was labeled on a target. Gaze on the touching hand was scored against the position of the experimenter’s ring. The gaze-touch distance is closer to mark-directed looking but rests on fewer frames and has lower power.

## Results

### Gaze to the self-image (no-touch condition)

In the five disjoint regions, incidence-rate ratios (IRRs) for live mirror versus gray screen were 11.36 at face center (95% CI 9.49–13.61), 2.82 at face periphery (2.45–3.24), 4.21 at hands/wrists (3.23–5.49), 5.87 at upper body (4.77–7.22), and 2.04 at lower body (1.66–2.51). All five survived Benjamini-Hochberg false-discovery-rate correction (FDR; Benjamini and Hochberg, 1995; Figure 3). All five remained FDR-significant when the model was restricted to the 87 days with both live-mirror and gray-screen trials or fitted as a conditional model on the paired days (supplementary material, Statistics). Keypoint-level results are given in the supplementary material (Supplementary results).

**Figure 3.**
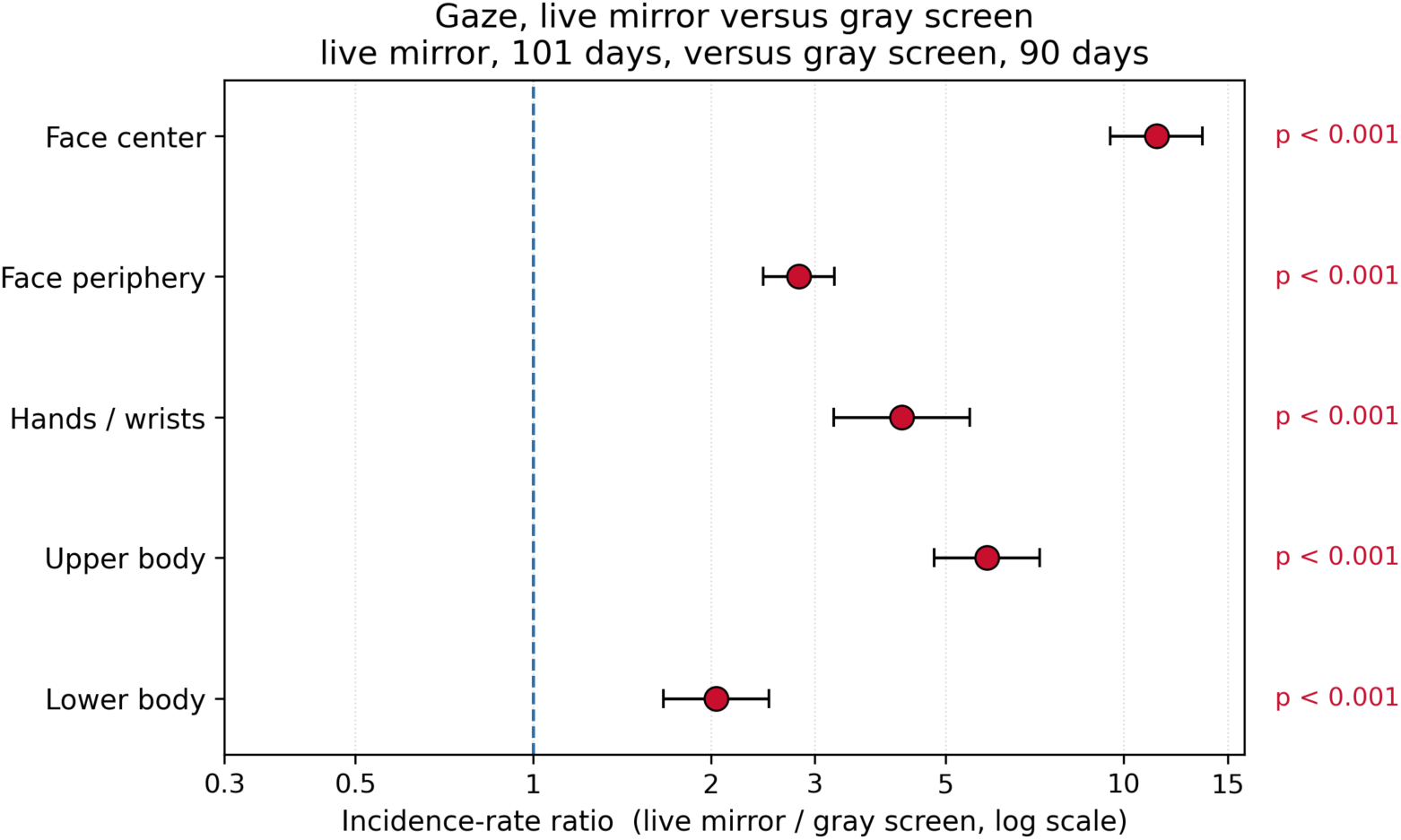
Gaze on five body regions, live mirror versus gray screen, in the no-touch condition. Dots show incidence-rate ratios (IRR, live mirror / gray screen) on a log scale and bars show 95% confidence intervals. The dashed line marks no difference (IRR = 1). Daily counts of gaze samples were modeled with a negative binomial model with a log-exposure offset, one data point per recording day (live mirror 101 days, gray screen 90 days), and the hands/wrists model used a quasi-Poisson fallback (Pearson scale 46.1). Numbers at the right are p values corrected across the five regions (Benjamini-Hochberg false-discovery rate, FDR). Red dots mark FDR p < 0.05.

Samples labeled no gaze detected are those for which the tracker returned no gaze point within the calibrated area, whatever the cause (Methods). Head fixation lowered their share from 0.71 to 0.18 (supplementary material, Detailed methods), so head movement and orientation account for much of it. They were more frequent under the gray screen: on the 87 days with both live-mirror and gray-screen trials the median share was 0.71 under the gray screen and 0.64 under the live mirror (paired Wilcoxon, FDR-significant across the two labels), while outside-criteria samples did not differ (0.28 versus 0.27). Because exposure counts no-gaze samples, a higher no-gaze share lowers a trial type’s rates. With no-gaze samples removed from the exposure, all five regions remained FDR-significant, with smaller ratios (supplementary material, Supplementary results).

### Live mirror versus video (prediction 3)

In the live mirror versus video comparison, using the live-mirror trials of the no-touch sessions and matched by recording day (the 13 days with video sessions), the live image did not draw more looking at the face. Hands/wrists (IRR 1.97, 95% CI 1.21–3.22) and upper body (1.88, 1.18–3.00) gaze rates were higher under the live mirror, and face periphery was *lower* (0.65, 0.45–0.93). All three survived FDR. Lower body (1.41, 0.99–2.00; corrected p = 0.071) and face center (0.80, 0.59–1.09) did not (Figure 4). In a conditional model on the paired days (supplementary material, Statistics), hands/wrists (IRR 2.00, 1.36–2.93), upper body (1.96, 1.34–2.87) and face periphery (0.63, 0.44–0.89) remained FDR-significant, lower body also reached significance (1.36, 1.02–1.81; corrected p = 0.042), and face center did not differ (0.78, 0.56–1.08). With standard errors clustered by recording day instead, hands/wrists and upper body also remained FDR-significant (corrected p = 0.008 each), lower body reached significance (corrected p = 0.043), and face periphery did not (corrected p = 0.054). The share of samples with gaze detected did not differ significantly between the live mirror and the video (median 0.31 and 0.30; p = 0.31), but, in an exploratory comparison, of the gaze on the 25 keypoints, the share on the six face keypoints (face center and periphery) was smaller under the live mirror on all 13 days (median 0.71 against 0.85; p = 0.0002). Under the live mirror, therefore, more of his gaze on the keypoints went to the hands and body.

**Figure 4.**
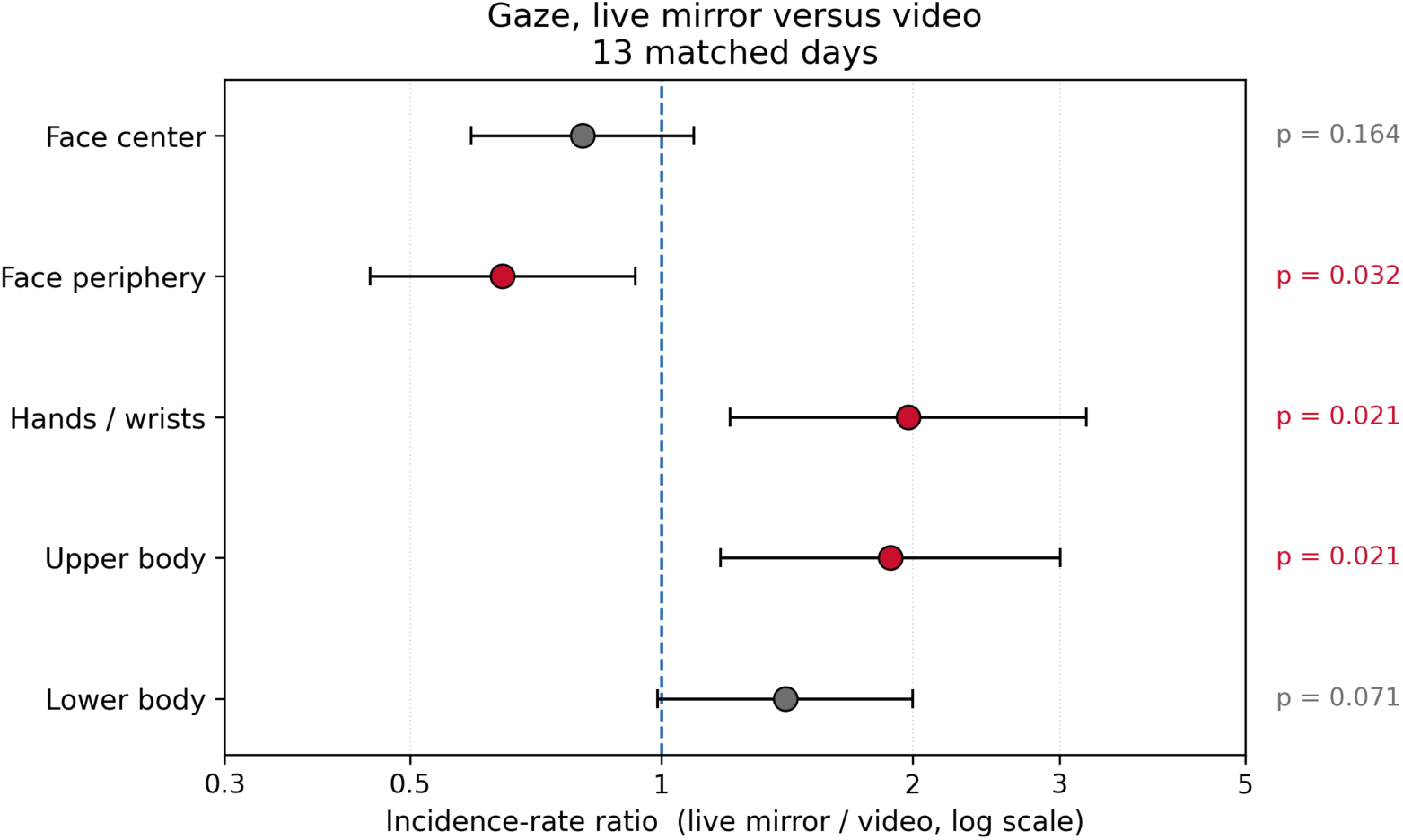
Gaze on five body regions, live mirror versus video. Dots show incidence-rate ratios (IRR, live mirror / video) on a log scale and bars show 95% confidence intervals. The dashed line marks no difference (IRR = 1). Live-mirror trials of the no-touch sessions were matched to the video trials by recording day (13 days) and compared with a negative binomial model with a log-exposure offset. Numbers at the right are p values corrected across the five regions (FDR). Red dots mark FDR p < 0.05, gray dots mark regions that are not significant.

At the keypoint level, the face-periphery reversal was an ear effect (right ear IRR 0.23; left ear 0.43; both FDR-significant). The ears were also tracked at different rates in the displayed recordings and in the live sessions (left ear in 0.72 against 0.54 of frames, right ear in 0.75 against 0.88). This is expected from the viewing angle: when he looked at the live image he faced the display, so it showed his ears from the front, whereas a recording could show them from the side. The ear effect is therefore not given a behavioral reading. The smaller face share under the live mirror held without the ears (0.70 against 0.83, lower on all 13 days), and the hand and upper-body results do not involve the ears. FDR-significant *increases* under the live mirror were abdomen, left outer upper arm, left elbow, left wrist, right foot, and both knees. Within the lower body, the knees and the right foot were higher under the live mirror, whereas the crotch, which the chair held in place, was not (IRR 0.44, not significant), which is why the region as a whole fell short of FDR. Without the crotch, the lower body was higher under the live mirror (IRR 1.69, 95% CI 1.22–2.35). Eyes, nose, and mouth did not differ after FDR.

### Visuo-tactile looking (touch condition, prediction 4)

Under the live mirror, the missing-gaze rate fell across the 29 days of the touch condition (Spearman ρ = −0.84, FDR-significant), from 1.00 on the first day to 0.33 on the last (Figure 5A). Touch-series days 1–4 were the first recordings with the set-up and came before any no-touch session, and without them the decline remained (ρ = −0.76, p = 1 × 10^−5^, 25 days). In an exploratory check, the added gaze fell on targets: of the touch frames with gaze detected, the share within 10 cm of a body part or the touching hand rose from 0.50 in touch-series days 1–10 to 0.86 in days 20–29 (ρ = +0.67). The mean gaze-touch distance, available on 27 days, also declined (ρ = −0.41, FDR-significant in the primary test), but that decline was not significant once dependence between neighboring days was taken into account (block permutation p = 0.16; supplementary material, Statistics).

**Figure 5.**
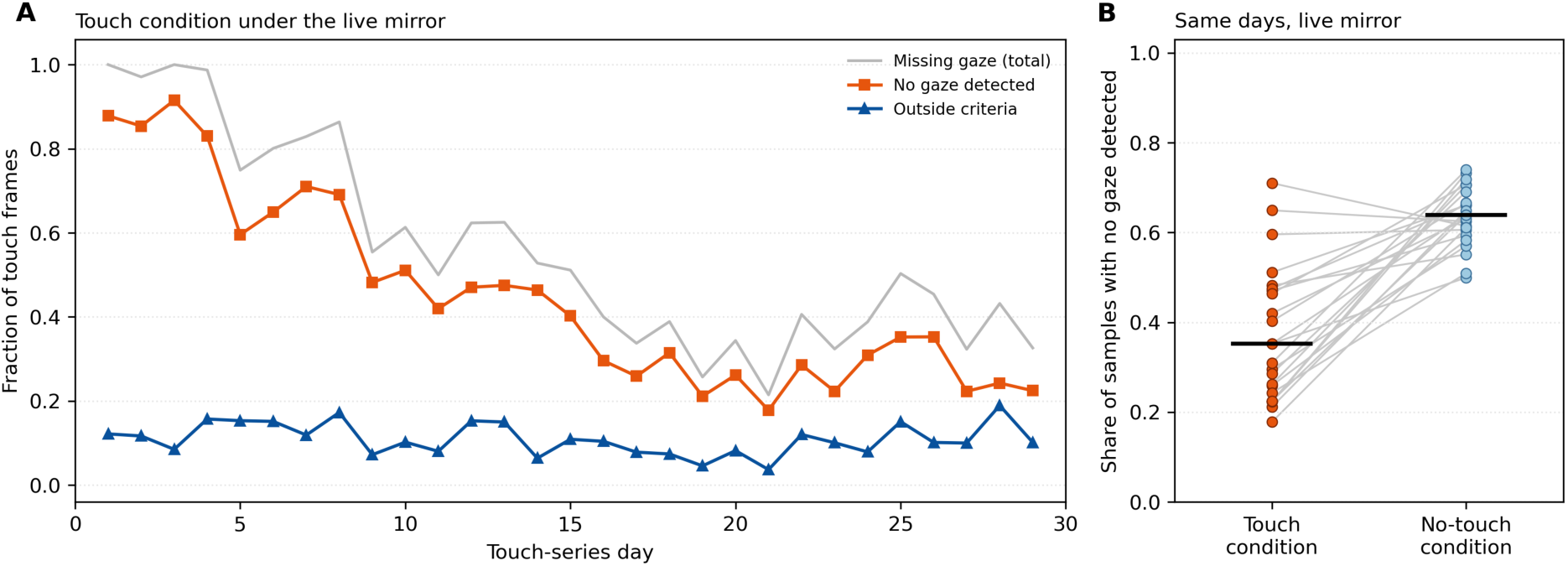
Gaze in the touch condition under the live mirror. **A**, fraction of touch frames without a gaze label on a target, for each of the 29 touch-series days: total missing gaze (gray line), frames with no gaze detected (orange squares), and frames with gaze detected but outside the distance criterion (blue triangles). **B**, share of samples with no gaze detected in the touch condition (orange dots) and in the no-touch condition (light-blue dots) on the 23 days that include both. Gray lines join the same day and black bars are medians. Touch-series days 1–4 preceded the no-touch series, and the trend holds without them (ρ = −0.76).

Over the 29 days of the touch condition, the share of frames with no gaze detected fell (Spearman ρ = −0.88, p < 0.001, uncorrected), and the share outside criteria did not change significantly (ρ = −0.27, p = 0.16). On the 23 days with both conditions under the live mirror, the share of samples with no gaze detected was lower in the touch condition than in the no-touch condition (median 0.35 versus 0.64; Wilcoxon signed-rank p = 3.3 × 10^−6^; lower in the touch condition on 21 of 23 days; Figure 5B). On those days the share in the touch condition fell across days (Spearman ρ = −0.80), while the share in the no-touch condition showed no significant trend (ρ = +0.19, p = 0.39).

Because the touch, and the experimenter’s hand in the image, can draw gaze around the moment of contact, the comparison was repeated, as an exploratory check, after excluding the contact frames and 1 s before and after each contact (with the same transition scrub in both conditions). There the difference was smaller and not significant (0.53 versus 0.64; p = 0.080; lower on 15 of 23 days), and the share in touch sessions started above that in no-touch sessions and fell below it across the series (Spearman ρ of the difference with day = −0.83, uncorrected). The difference between the conditions therefore lay mostly around contact. With a block permutation that keeps the dependence between neighboring days (supplementary material, Statistics), the decline of the missing-gaze rate in the touch condition remained significant (p = 0.001).

### Movement and agency

Paired Wilcoxon tests on gap-aware path length of the tracked keypoints, 87 days, showed slightly *less* face motion under the live mirror than under the gray screen: median ratio 0.89 for face center (95% bootstrap CI 0.86–0.96) and 0.90 for face periphery (0.85–0.98), both FDR-significant. Hands/wrists, upper body, and lower body did not differ, and their intervals include 1 (Figure 6). The crotch, which the chair held nearly still, moved as little under the live mirror as under the gray screen (0.223 against 0.227 analysis pixels per tracked frame pair), so display light or tracking jitter does not explain the face difference. Together with the gaze results, this shows that the animal looked more at the face and body under the live mirror than under the gray screen, without moving the face more.

**Figure 6.**
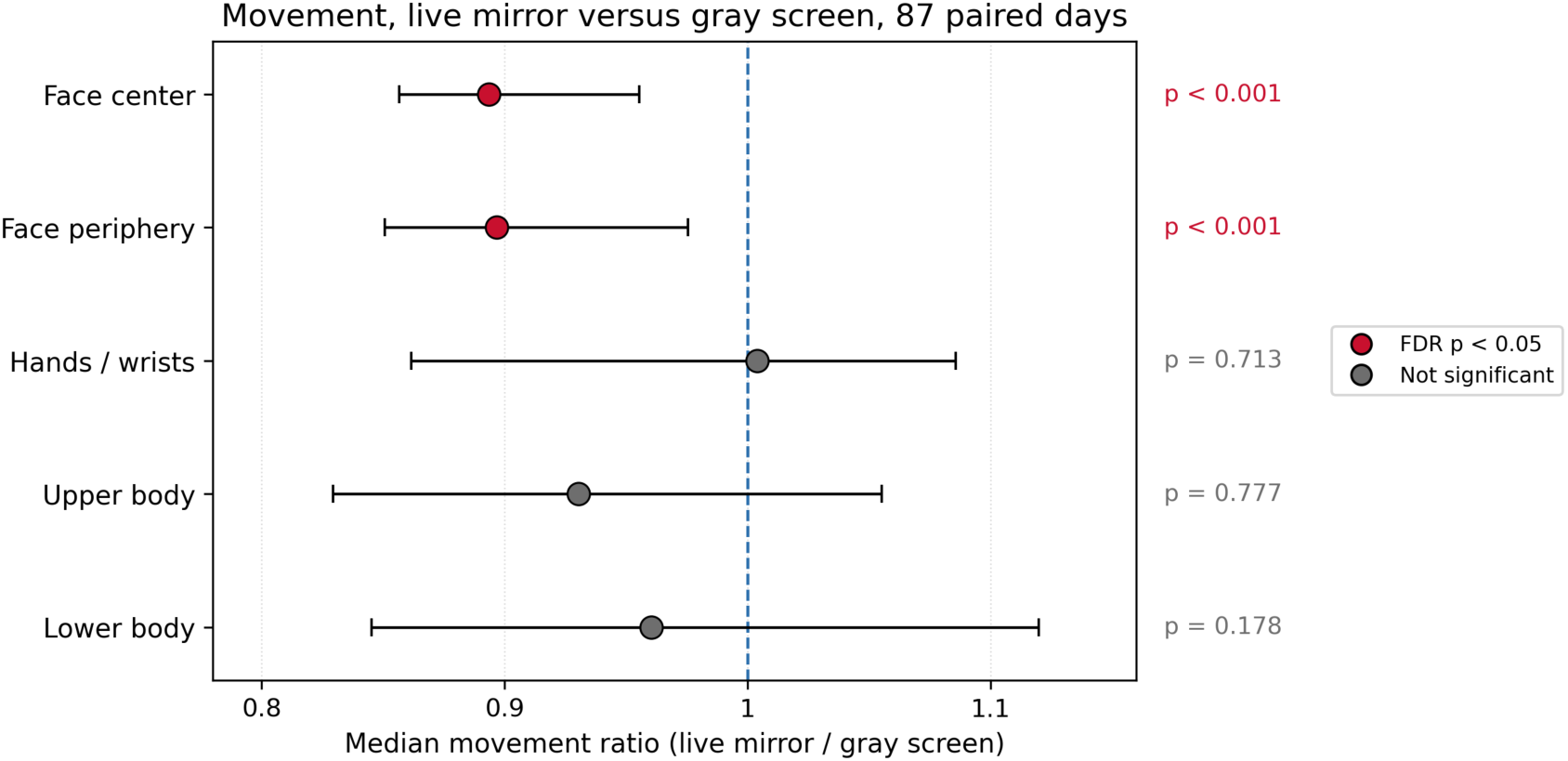
Body movement, live mirror versus gray screen. Dots show the ratio of median daily path length (live mirror / gray screen) per region on 87 paired days, and bars show 95% bootstrap confidence intervals (10,000 resamples of paired days). The dashed line marks no difference (ratio = 1). Path length is the displacement between consecutive tracked frames, summed over the keypoints of a region and divided by the number of tracked frame pairs. Red dots mark regions with FDR p < 0.05 (paired Wilcoxon test across days, corrected across the five regions). The numbers at the right are the corrected p values.

The video-versus-live comparison of movement used every frame of the camera recording made during video trials (the animal’s own movement while the video played) against live-mirror frames (13 paired days), and showed no FDR-significant region effect. In an exploratory analysis across the 101 live-mirror days, movement decreased at the face center, face periphery and upper body, and the lower body showed a similar decline (Spearman ρ −0.50 to −0.54 for these four regions; block permutation p ≤ 0.015), but movement did not change significantly at the hands/wrists (ρ = −0.25, block permutation p = 0.12). The lower body’s path length was at the level of the nearly still crotch, so its decline cannot be separated from a decline in tracking noise.

### Change across days with the digital image (prediction 1)

Across the 101 live-mirror days of the no-touch condition, the rate of gaze on each of the five regions changed with day number (Spearman trends: face center ρ = −0.53, face periphery ρ = −0.30, hands/wrists ρ = +0.30, upper body ρ = +0.31, lower body ρ = +0.37). With a block permutation that keeps the dependence between neighboring days, all five Spearman trends remained below p = 0.05 (face center p < 0.001, face periphery 0.022, hands/wrists 0.040, upper body 0.030, lower body 0.023). Face looking fell and looking at hands and body rose (Figure 2, left column).

To see when the changes became detectable, we pooled the days into 10-day blocks and compared each block with the first (days 1–10; Figure 2, Table S1). Face-center and face-periphery looking were already lower in days 11–20 and stayed lower in every later block. The rises came later: upper-body looking differed from the first block from days 61–70 on, hands/wrists looking in three of the four blocks from days 61–101, and lower-body looking rose already in days 11–30, fell back, and was higher again from days 61–70. The face drop is therefore front-loaded, and the body rise comes later, mostly in the second half of the series. After a break in recordings that followed live-mirror day 61 and included eight days of glass-mirror training, looking at the face center, hands and lower body rose briefly. Upper-body looking had begun to rise earlier, and hands/wrists looking rose again to a peak in days 71–80.

#### Gaze detected on the display across days (exploratory)

In the no-touch condition under the live mirror, the share of samples with gaze detected fell across the 101 days (Spearman ρ = −0.53, p < 0.001; block permutation p = 0.001; median 0.48 over days 1–10 and 0.32 over days 91–101; Figure S1). The share of samples without detected gaze therefore rose.

#### Region trends with no-gaze samples removed from the denominator

The share of samples without detected gaze rose across the series, which lowers every region rate, so we repeated the analyses, as an exploratory check, with rates computed on samples with gaze detected (count divided by exposure minus no-gaze samples; Figure 2, right column). The fall in face-center looking and the rises at the hands/wrists, upper body, and lower body remained, and the rises began earlier (supplementary material, Supplementary results).

### Gaze and movement across body parts (prediction 2)

To test whether gaze follows movement, we compared the 25 keypoints (face and body). Across the keypoints, the live-mirror gaze rate was weakly related to the keypoint’s path length (Spearman ρ = +0.38, p = 0.058; Figure S2). The relation came from the face: eyes, nose, and mouth move more and receive far more gaze. Across the 19 non-face keypoints it was absent (ρ = −0.13, p = 0.61), so prediction (2) was not supported among the body keypoints. Within single days, the rank correlation across keypoints between gaze rate and path length was positive (median per-day ρ = +0.35 over 101 days; Wilcoxon against 0, p < 0.001), but without the face keypoints it was small (median ρ = +0.07, p = 0.017). Path length was lowest at the crotch, which the chair held in place (0.49 mm on the display per tracked frame pair), and excluding it did not change the correlations (ρ = +0.40 across 24 keypoints; −0.11 across the 18 body keypoints). These tests are exploratory and were not corrected for multiple testing.

### Live mirror versus video across days (prediction 3)

To test for live-video divergence, we asked whether attention to the live image and to the video changed differently across the days of the matched calendar (the same 13 days, within live-mirror days 44–59). In none of the five regions did the trial-type-by-day interaction survive FDR (smallest corrected p = 0.45; Figure S3). The upper body came closest: its rate rose across days under the live mirror (IRR 1.48 per SD of day; 1 SD = 3.7 days) and changed little under video trials (1.07), a difference in the direction suggested by the idea that the live image holds attention more as days pass (interaction IRR 1.39, 95% CI 0.95–2.03, uncorrected p = 0.090). The share of samples with gaze detected showed no interaction (IRR 1.03, 95% CI 0.85–1.25, p = 0.73). With only 13 days, these tests could only detect large differences in change across days.

## Discussion

Of the four predictions, (1) sustained attention was not supported for the share of gaze detected on the display, which fell across days in the no-touch condition, although looking at the hands and body rose. (2) Gaze following movement was not supported among the body keypoints. (3) Live–video divergence was supported for the level of looking at the hands and upper body, but a difference in change across days was not detectable over 13 days. (4) Touch-linked looking was partly supported: gaze was detected more often during touch as days went by, but the difference from the no-touch condition lay mostly around contact.

### Using a new medium versus having an innate skill

These observations concern the process of coming to use a new image of the self, not whether macaques as a species have MSR. The subject had already shown self-directed use of a glass mirror, and macaques sit at the border between species that do and do not show MSR. Moving the self-image from a glass mirror to a digital image changed the image quality and brightness and added a delay of about 375 ms. In the experimenters’ observations, his self-recognition was weaker or less stable on the digital image than on the glass mirror, especially early, possibly because of these differences and because the medium was new to him. The gaze and movement measures do not show when self-recognition was present. Instead, their changes across the series describe how his use of, and attention to, the new self-image developed. That is closer to Chang and colleagues’ demonstration that macaques can acquire mirror-directed behavior after visual-somatosensory or visual-proprioceptive pairing (Chang et al., 2015, 2017) than to Gallup’s original all-or-none test (Gallup, 1970, 1977), and it is the same class of question Zhang et al. (2025) asked when MSR-trained monkeys needed a short exploration period before using a third-person back video.

The large live-versus-gray differences show that the animal attended to the displayed image: gaze landed on the face and body far more often when the display carried the live image than when it was gray. That contrast checks attention to the display, but it cannot show selectivity within the image, which is what the video comparison adds.

The video trials separate *contingency* from “another monkey that looks like me”. If the animal had responded to the image only as a monkey face, the live mirror and the video should not have differed, but they did differ, at the hands and upper body, while face-center looking did not. This is consistent with an effect of contingency on where he looked, but two other differences between these trial types could contribute. The video may have been more novel, but its face share showed no sign of novelty wearing off across the 13 days (ρ = +0.21, p = 0.49). Its displayed motion also differed, but the video showed less face motion than the live image (0.84 times), which would predict more face looking under the live mirror, not the smaller face share that was found. At the hands/wrists and upper body, the displayed motion was about the same in the video as in the live image (1.01 and 1.02 times), and at the lower body the video showed more motion (1.39 times), so more displayed motion does not explain the greater looking at the body under the live mirror.

In the informal mark tests on the digital image (Methods), he passed on a few occasions, mostly late in the series, and less consistently than with the glass mirror. Because these checks were not scored, the recordings cannot show when self-recognition of the digital image emerged. What the series does show is that looking at the live image of his body, especially toward the hands and trunk, changed with experience of the digital image, and that during touch gaze was detected on the display more often as days went by, in a direction consistent with learning to *use* the new medium.

How such learning happens may depend on the experience given. Monkeys can use a mirror to find hidden objects without passing the mark test (see Chang et al., 2017), and in Chang et al. (2015) mirror habituation alone was not followed by passing. Passing has followed experience that ties the image to the felt body, either through rewarded training (Chang et al., 2015, 2017), an approach criticized as conditioning (Anderson and Gallup, 2015), or through habituation with touch and passive limb movement in front of a mirror and no reward for self-directed behavior (Bretas et al., 2021). The touch sessions here resembled the second kind, on the digital image, and in the no-touch condition looking at his hands and body rose across the series. This fits the idea that the link between the image and the felt body can be built without conditioning, but because touch experience and days with the digital image grew together, the present data cannot show that the touch sessions caused the rise (Limitations).

Gaze detection on the display changed in opposite directions in the two conditions. In the no-touch condition the share of samples with gaze detected fell across the 101 days (ρ = −0.53), which waning interest in a passively viewed display could produce, although head movement and tracking also affect this share. In the touch condition the pattern was the reverse: gaze was detected more often during touches as days went by (see below). On the 23 days with both conditions, it was also detected more often in the touch condition than in the no-touch condition (median no-gaze share 0.35 versus 0.64). Much of that difference lay within 1 s of a contact. In the rest of the touch sessions, gaze was at first detected less often than in the no-touch condition and more often as the series went on. One reading that fits both conditions is that a display tied to a felt touch holds attention where a passive display does not, in line with the idea that contingent events sustain attention to the image. The experimenter’s hand entering the image could capture gaze for reasons unrelated to self-recognition, habituation to the experimenter or to being touched could let gaze settle on the display more often, and the difference outside the moments of contact was not significant when pooled over days, so this reading is tentative.

The share of his gaze on the face was smaller under the live mirror than under the video on all 13 days, but that stretch (live-mirror days 44–59) was too short to show whether the difference grew: no region diverged significantly across those days, and neither did the share of gaze detected on the display. The upper body tended in the expected direction, rising under the live mirror and staying nearly flat under the video (interaction p = 0.090), and over the full 101 days looking at the hands and body rose under the live mirror while his movement did not increase. Because the video sessions were confined to this window, the data cannot show whether the live–video difference was present from the start or changed after day 60, when looking at the body rose most. A longer matched series would be needed to test whether the live–video difference itself grows with experience of the digital image.

### Gaze: from face to body

High face-center looking is expected for a primate watching a primate face, including his own. The more informative pattern is the shift toward hands and body over the 101 live-mirror days, together with the live-versus-video difference: more looking at the hands and upper body, no increase in face-center looking, and a smaller share of gaze on the face. The live–video difference points the same way as the change across days, from the face toward the body, but it was measured on days 44–59, before most of the rise in body looking. It is consistent with contingency drawing gaze toward the body at that stage. It does not show that the later rise was driven by contingency. This may resemble the classic course of mirror familiarization, in which social responses to the image give way to self-directed ones (Gallup, 1970), although social responses were not scored here. Given the neck-plate, the hands and trunk become inaccessible to gaze without the display, and instrumental use of the image predicts that pattern better than a preference for interesting face content.

The drop in face looking came early: face-center and face-periphery rates were already lower in days 11–20 than in days 1–10 and stayed lower. This front-loaded drop does not mark the moment MSR appeared: early sessions probably contain more exploratory face looking, because a face attracts attention whether or not the animal uses the display as a mirror. With samples without detected gaze excluded, face-center looking kept falling across the series, whereas face-periphery looking fell early and then stayed flat (supplementary material, Supplementary results).

The later shift toward the hands and upper body, from about days 31–70 depending on region and measure, has a more specific explanation. Lower-body looking rose earlier, in days 11–30, fell back, and rose again from days 61–70. The hands and trunk are parts whose movement the animal produces but can see only through the display, and movement-coupling is what the delay degrades and the video removes. Once the animal has had time to register that coupling, looking may move toward the parts whose image answers to movements he cannot otherwise watch. The shift toward hands and body may therefore reflect the sense of agency over the image, and it says more about the process than the early, undirected attention to the face. The shift was not a by-product of moving more: over the same days, movement of the face and upper body decreased and movement of the hands did not change. What changed was where he looked, toward the parts whose image follows his own movements. The keypoint analysis gives this explanation only weak support: gaze rate and path length were positively but not significantly correlated across the 25 keypoints (ρ = +0.38, p = 0.058), but the relation came from the face and was absent among the 19 body keypoints (ρ = −0.13), and within days it was small once the face was excluded (median ρ = +0.07). Prediction (2) was therefore not supported among the body keypoints, although the delay of about 375 ms and noise in path length could both have worked against detecting such a relation, and the explanation remains a hypothesis.

### Gaze during touch

During touch, gaze was detected more often as days went by (missing-gaze rate ρ = −0.84 across the 29 touch-series days), and more of the detected gaze fell within 10 cm of the body or the touching hand. This does not show that he looked at the touched site. The image also showed each touch about 375 ms after it was felt, a delay at which visuo-tactile binding is weaker in humans (Shimada et al., 2009). The mean gaze-touch distance also declined (ρ = −0.41), but that trend did not survive the block permutation (p = 0.16) and rests on fewer frames, so we claim only that gaze was more often detected on the body or the touching hand during touch as experience accumulated. A rise in detected gaze could also be a tracking artifact rather than attention to the felt body. The decline came from fewer samples with no gaze detected, and it did not appear in no-touch sessions recorded on the same days (ρ = +0.19), so a general drift in eye tracking is unlikely. Across the series the share of samples with gaze detected in the no-touch condition fell while his movement also decreased, so becoming stiller did not by itself improve tracking. These two checks do not exclude a change in his head orientation during touch, for example from bracing or turning toward the experimenter early on to facing the display later. A frame-wise estimate of head orientation from the face keypoints showed that he faced the display more often as the series went on, but missing gaze declined both in frames with the head toward the display and in the other frames, so the change in orientation explains almost none of the decline (supplementary material, Supplementary results). The estimate separates orientation only weakly, so this check is limited. Whether SII neurons take part in this visuo-tactile looking is a hypothesis for future recordings (Outlook).

Gaze is an indirect, continuous index of attention to the self-image. These measures are therefore best read as a window on how his use of the image develops, not as a direct indication of self-recognition. Taken over the whole series they describe a continuous process: how often gaze lands on the body, with and without touch, under which trial types, and how that changes as the digital image becomes familiar. The trial-type differences are markers of self-directed *attention*, not proof that the animal did or did not recognize himself, and the value of the behavioral record lies in the change across days, which a single pass or fail test would not capture.

### Agency is only weakly visible in keypoint path length

If the live mirror were merely more arousing or more social than a gray screen, face and body motion might have increased. On 87 days, the path length of face keypoints was slightly lower under the live mirror (median ratios 0.89 and 0.90), and hands and trunk did not differ. Path length does not measure the sense of agency in Gallagher’s (2000) sense: the experience of being the author of the movement. The video trials remove contingency, but the movement result shows only that the live mirror did not increase face motion. Slightly lower face motion under the live mirror has a plausible attentional account (stillness while inspecting an image), so it is not taken as evidence about agency or body ownership. Video-versus-live movement showed no significant difference at the region level (*n* = 13; too few days to show equality) and does not add an agency contrast. Taken together, the movement data constrain how the gaze results should be read: the trial types differed in where the animal looked, without the animal moving more under the live mirror, so the gaze effects are not explained by a general rise in movement when the live mirror was present. Movement serves here as a rough control for arousal. Gaze, as a proxy for attention, is probably the more informative indicator of how the animal perceives agency over the image: where he looks while his own movements are, or are not, reflected in the image shows whether he is tracking that relation.

### Limitations

This is a case study of a single subject, so its value lies in the development it documents rather than in a general account of how MSR works: the measures reported here show how self-directed looking and visuo-tactile looking evolved in this animal alongside his earlier, informally observed glass-mirror self-recognition. Touch sessions were interleaved with the no-touch sessions through about the first three quarters of the series, so the number of touch sessions he had experienced rose almost in step with the number of days he had seen the digital image (r = 0.93). The rise in looking at the hands and body could therefore come from familiarity with the image, from the touch experience, or from both, and this design cannot separate them. The animal also used a glass mirror during the series, including eight days of glass-mirror training without recordings after live-mirror day 61, just before the rise in body looking (Figure 2), and this experience, too, cannot be separated from familiarity with the digital image.

The recorded-video control covered only part of the series: video sessions were run on 13 days within live-mirror days 44–59. The live–video comparison therefore describes one stage of the series. It cannot show whether the live image already drew more gaze to the hands and body early on, whether the difference grew as body looking rose after day 60, or whether the changes across the 101 days reflect contingency rather than familiarity with the image, touch experience or glass-mirror experience. Because video sessions alternated with the same day’s live-mirror sessions, the video block may also have affected looking under the live mirror on those days, and the rise in body looking began after it ended (Figure 2). In an exploratory check, gaze on the face center and the lower body under the live mirror was lower on live-mirror days 44–59 than on days 28–43, while the share of samples with gaze detected did not differ, and gaze on the three body regions on days 60–75 was higher than on both earlier windows. Whether the video sessions caused this dip cannot be told: only three days in that window had no video session, and live-mirror sessions came both before and after the video session on only two days.

Other limitations concern the measures. The live image was delayed by about 375 ms, which may have weakened both the motor and the visuo-tactile contingency. Samples with no gaze detected have several causes that the data cannot separate, among them head movement and orientation, and the tracker was used through a virtual display area on a display larger than its specified screen size. The gaze targets were the tracked keypoints, which cover the body unevenly. The video differed from the live image not only in contingency but possibly in novelty and in displayed motion. The mark tests on the digital image were informal checks and were not scored, so they cannot show whether he recognized himself on the display. Finally, the analyses listed in the supplementary material (Statistics) as added after the main results were known are exploratory.

### Outlook

A second subject, analyzed with the same day-level rules and with cross-subject trials in which one subject sees the other’s video or live image, would show which of these patterns are idiosyncratic. A digital mark-test protocol scored on the same calendar as the gaze series would reconnect the present attention measures to a classical MSR criterion, which is the assay Oka and Isoda (2026) treat as the available macaque link to pre-reflective recognition. Crossing the touch condition with video trials would test visuo-tactile looking when the visible body is not contingent. Video trials interleaved across the whole series, from the first day with the live image, would show whether the effect of contingency changes with experience. A non-contingent control matched for novelty, such as a recording shown as often as the live image, would separate contingency from familiarity, and a within-time analysis asking whether gaze moves to a hand in the second after it moves would test prediction (2) more directly than the comparison across keypoints. Aligning gaze to each contact, from before the touch to after it, would show whether he came to look at a site before it was touched, which would point to anticipation guided by the approaching hand in the image rather than a response to the seen contact. If physiology is added later, SII/PV recordings under the same conditions and trial types would test the hypothesis that SII neurons, which can keep responding to stimulation seen only in a mirror (Bretas et al., 2021) and often need complex, real-world-like visual stimuli (Hihara et al., 2015), support visuo-tactile looking on the medium that this animal actually saw.

## Conclusion

In one macaque that had passed informal mark tests with a glass mirror, a live image delayed by about 375 ms drew more gaze to the hands and upper body than a recording of the same animal did, and, in an exploratory comparison, a smaller share to the face. Across 101 days with the digital image, looking moved the same way, from the face to the hands and body, with most of the rise in body looking after a break in recordings that included glass-mirror training, while his movement did not increase. In the touch condition, gaze was detected more often during touches as days went by, and more of it fell close to the body or the touching hand. Its difference from the no-touch condition lay mostly around contact. Gaze did not follow movement among the body keypoints, and the live–video difference did not detectably change over the 13 matched days.

These are measures of attention, not proof of self-recognition, and they come from a single animal. Followed across days instead of scored once, they indicate how attention shifts as a self-image becomes familiar, from the face toward the hands and body and, during touch, more often onto the body or the touching hand. These results therefore offer insight into how gaze and somatosensation may contribute to the development of a bodily self in a mirror image.

## Ethics

All procedures were approved by the RIKEN Animal Experimental Committee (approval number A2018-05-8) and were conducted in accordance with the National Institutes of Health Guide for the Care and Use of Laboratory Animals. The study is reported following the ARRIVE guidelines.

## Data accessibility

The data tables and the analysis code that reproduce the statistics and figures of this article are available from Zenodo (Bretas et al., 2026): https://doi.org/10.5281/zenodo.24736237.

## Declaration of AI use

We have used AI-assisted technologies in creating this article: in preparing the code for the analyses, in revising the manuscript and in checking the English.

## Authors’ contributions

R.B.: conceptualization, methodology, software, investigation, formal analysis, data curation, visualization, funding acquisition, writing—original draft, writing—review and editing; B.T.: methodology, investigation, funding acquisition, writing—original draft, writing—review and editing; A.I.: conceptualization, supervision, funding acquisition, writing—review and editing. All authors gave final approval for publication and agreed to be held accountable for the work performed therein.

## Acknowledgements

We thank Prof. Takuya Hayashi at RIKEN and his team, in particular Chiho Takeda and Akihiro Kawasaki, for technical support and animal care.

