## Supplementary data for "Gaze to a live digital self-image in a mirror-habituated macaque: longitudinal case study with and without touch, compared with a recorded self-image"


#### Detailed methods

Gaze was recorded with a Tobii Pro Nano eye tracker (60 Hz). Gaze positions and body-part positions were expressed in the frame of the analysis video: the portrait recordings were scaled to 406 × 722 px at 30 frames/s, and DeepLabCut was run on these frames. The 65-inch 16:9 panel was mounted in portrait (image area 80.9 × 144.0 cm), so one analysis pixel is 1.99 mm on the display in both directions. The manufacturer specifies an accuracy of 0.3° under optimal conditions, about 0.6 cm (3 analysis px) on the display at a viewing distance of about 120 cm. This is a best case, because the animal sat near the far end of the tracker's operating range. The DeepLabCut network (ResNet-101) was trained on 267 labeled frames from at least 39 sessions, with 95% of them used for training. Across all labeled points, which also included the experimenter's hands and objects, its mean error was 2.2 px on the training frames and 9.1 px (about 18 mm on the display) on the held-out frames, or 6.5 px (about 13 mm) for detections with a likelihood above 0.6. The analyses used the stricter threshold of 0.9. Anatomical gaze windows were defined separately for each condition: no-touch analyses, including video trials, used a 15-pixel view-distance criterion (3.0 cm on the display), and touch-condition analyses a 50-pixel criterion (10.0 cm). Each video frame was labeled from one tracker sample, the first at or after the end of the frame, and the two eyes' gaze points were combined when both were valid. In the touch-session files, which exist in both a 15-pixel and a 50-pixel version, the counts of samples with no gaze detected are identical and only the outside-criteria counts change. The decline in missing gaze in the touch condition across days is carried by no-gaze samples and so does not depend on the criterion, whereas the split between labeled body parts and outside-criterion samples does.

Non-anatomical labels were excluded from the body-part counts (no gaze detected, outside criteria, experimenter hands, food items, and trial-type tags).

A count is the number of labeled video frames (30 per second, each labeled from one tracker sample) whose gaze fell in a region. Exposure is the number of labeled samples in that trial type on that day after transition scrubbing, including no-gaze and outside-criterion samples, so an IRR is a ratio of shares of samples. Consecutive samples inside one fixation are not independent, but the negative-binomial dispersion term absorbs some of that dependence.

Around live-mirror and gray-screen transitions, 8 s of video on each side of the switch were scrubbed (30 frames/s, 240 frames per side). A transition is a switch between the gray-screen and live-mirror labels. A change to or from an unlabeled stretch is not a switch.

Body movement was measured from DeepLabCut CSVs (Mathis et al., 2018; 25 keypoints matching the gaze anatomy list; likelihood threshold 0.9). Displacement was accumulated only between temporally adjacent valid detections (frame difference of 1) and normalized by the number of adjacent pairs (gap-aware path length). Days with no adjacent tracked pairs in a trial type were treated as missing, not as zero movement, and dropped from paired tests. Movement frames were *not* transition-scrubbed.

Some recording days contribute both trial types of a comparison (overlapping days) and others only one (non-overlapping days). Each contrast uses the days that contribute exposure to its arm (see Statistics).

Gray-screen trials occurred in touch sessions on only four days, and only two of those days also had live-mirror trials in the touch condition. This is fewer than the three paired days needed, so the paired gray-versus-live comparison in the touch condition was not run. The unpaired missing-gaze rates are shown in Figure S4.

Ten later no-touch days were recorded with the head fixed, as preparation for neural recordings in a separate experiment, and their sessions contained only gray-screen trials. Head fixation was identified from the tracked nose: in those sessions it stayed on average within 0.8–2.0 mm of its median position on the display, against at least 2.4 cm in every other recording. No touch session, no session with video trials, and no session with live-mirror trials was head-fixed. Head fixation raised gaze detection (median share of samples with no gaze detected 0.18, against 0.71 on head-free gray-screen days) and changed where detected gaze fell (median share of detected samples outside any target 0.90, against 0.95 on head-free gray-screen days and 0.78 under the live mirror). It also reduced face, hand and lower-body movement. These days were therefore excluded from all analyses. Two touch sessions recorded on the day before the touch series began carried no trial-type labels and were not analyzed, and that day is not counted among the 121 recording days.

The animal was provided by NBRP "Japanese Monkeys" through the National BioResource Project of the MEXT, Japan. The animal was housed individually in a room with other Japanese macaques, in a monitored indoor environment with controlled temperature and humidity and a natural light cycle, and experiments took place only during the light phase. Toys of varied materials, shapes and colors were provided as enrichment. Most nutrients came from balanced pellets for Japanese macaques, and the diet was enriched with fresh fruit and vegetables given in the home cage and in the experimental setting. All training used positive reinforcement, without painful stimuli or undue stress. The animal was moved to the primate chair by hand: the researcher guided him by the hand or arm. The animal's weight and health were checked regularly, and his condition was monitored by qualified professionals. No terminal procedure was part of this study.

#### Supplementary results

**Keypoints, live mirror versus gray screen.** Keypoint-level IRRs that survived FDR covered every face-center member (left eye, nose, right eye), the mouth, the left ear, every upper-limb and torso site, the crotch, and both hip joints, whereas the right ear, both knees, and both feet did not survive. The live-mirror versus gray effect is therefore a broad face-and-body looking increase, weaker at the knees and feet, not a uniform rise at every labeled part.

**No-gaze samples removed from the exposure, live mirror versus gray screen.** Refitting with no-gaze samples removed from the exposure left all five regions FDR-significant, with smaller ratios: face center 8.79 (95% CI 7.51–10.30), face periphery 2.17 (1.87–2.51), hands/wrists 3.96 (3.36–4.68), upper body 5.19 (4.33–6.21), and lower body 1.88 (1.57–2.26).

**Region trends with no-gaze samples removed from the denominator.** The fall in face-center looking and the rises at the hands/wrists, upper body, and lower body remained (Spearman $\rho = -0.31$, $+0.58$, $+0.56$, and $+0.57$, all FDR-significant) and stayed significant with the block permutation (face center $p = 0.018$, hands/wrists, upper body and lower body each $p < 0.001$). For face periphery the Spearman trend was not significant ($\rho = +0.09$, FDR-corrected $p = 0.36$) because its rate fell early and then stayed flat: it was lower than in days 1–10 from days 11–20 on. The rises were larger and began earlier than for all samples, at the hands/wrists from days 31–40 and at the upper body from days 51–60 (Table S1).

**Head orientation during touch.** To ask whether the decline in missing gaze during touch reflected a change in head orientation, each touch frame was classed from the DeepLabCut face keypoints (likelihood $> 0.9$) as toward the display (both eyes and the nose tracked, inter-eye distance at least 0.7 times the session's 90th percentile, and the nose within half an inter-eye distance of the midpoint between the eyes), turned (any other frame with a face keypoint) or without a face keypoint. The camera faced the animal from the display side, so a face toward the camera was taken as a face toward the display. The estimate separates orientation only weakly: head-fixed frames were all classed as toward, but in head-free no-touch frames gaze was detected on 0.45 of toward frames against 0.33 of turned frames. Across the 29 touch-series days, the share of touch frames with the head toward the display rose ($\rho = +0.83$, block permutation $p < 0.001$), and missing gaze declined both within toward frames ($\rho = -0.85$, $p = 0.001$) and within turned frames ($\rho = -0.78$, $p = 0.004$). From touch-series days 1–10 to days 20–29, the missing-gaze rate fell from 0.87 to 0.37 while the toward share rose from 0.26 to 0.54, and the shift in orientation accounted for less than 1% of that fall, because early in the series missing gaze was about as frequent in toward frames as in turned frames (0.86 and 0.87). The results were the same without touch-series days 1–4, without frames within 1 s of a head contact, and with other thresholds (inter-eye distance 0.6 and 0.8, nose offset 0.4 and 0.6).

**Table S1.** Change in gaze across the 101 live-mirror days, by region, for all samples and for samples with gaze detected. Each 10-day block was compared with days 1–10 (quasi-Poisson regression with a log-exposure offset; BH-FDR across all 45 block contrasts per measure). The table gives the first block that differs and, in parentheses, how many of the nine later blocks differ, and the rate ratio of days 91–101 to days 1–10.

| Region | All samples: first block (days) that differs from days 1–10 | Rate ratio, days 91–101 / days 1–10 (95% CI) | Samples with gaze detected: first block (days) that differs from days 1–10 | Rate ratio, days 91–101 / days 1–10 (95% CI) |
| --- | --- | --- | --- | --- |
| Face center | 11–20 (9 of 9 blocks) | 0.31 (0.23–0.41) | 11–20 (9 of 9 blocks) | 0.46 (0.37–0.57) |
| Face periphery | 11–20 (9 of 9 blocks) | 0.40 (0.30–0.54) | 11–20 (9 of 9 blocks) | 0.60 (0.46–0.78) |
| Hands / wrists | 61–70 (3 of 9 blocks) | 1.60 (1.06–2.40) | 31–40 (7 of 9 blocks) | 2.38 (1.70–3.33) |
| Upper body | 61–70 (4 of 9 blocks) | 2.77 (1.70–4.51) | 51–60 (5 of 9 blocks) | 4.13 (2.90–5.89) |
| Lower body | 11–20 (6 of 9 blocks) | 3.89 (2.29–6.62) | 11–20 (8 of 9 blocks) | 5.80 (3.78–8.90) |

### Supplementary figures

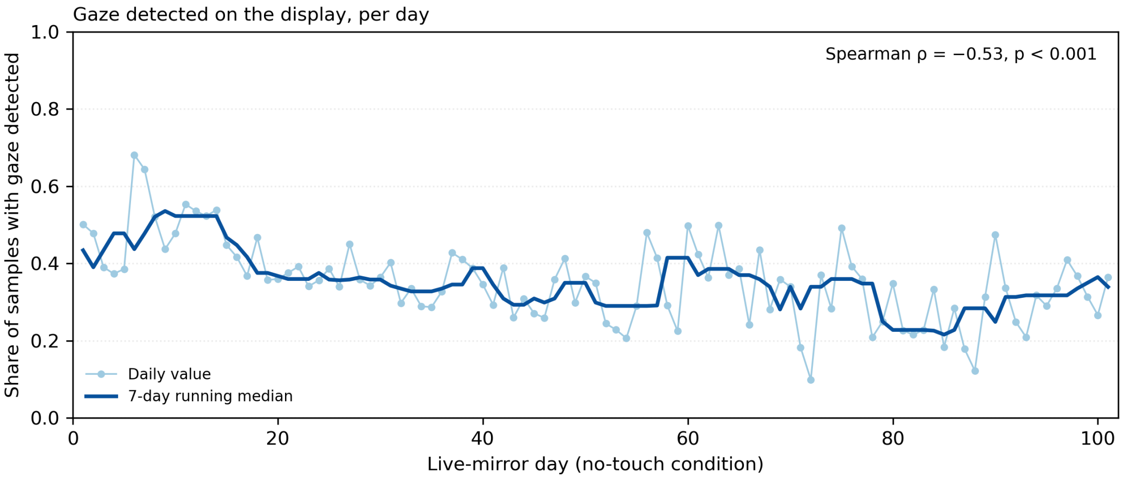


**Figure S1.** Share of no-touch samples under the live mirror with gaze detected, per day (101 days). Light-blue circles and thin line are daily values, and the dark-blue line is the 7-day running median. The annotation gives the Spearman correlation with day number.

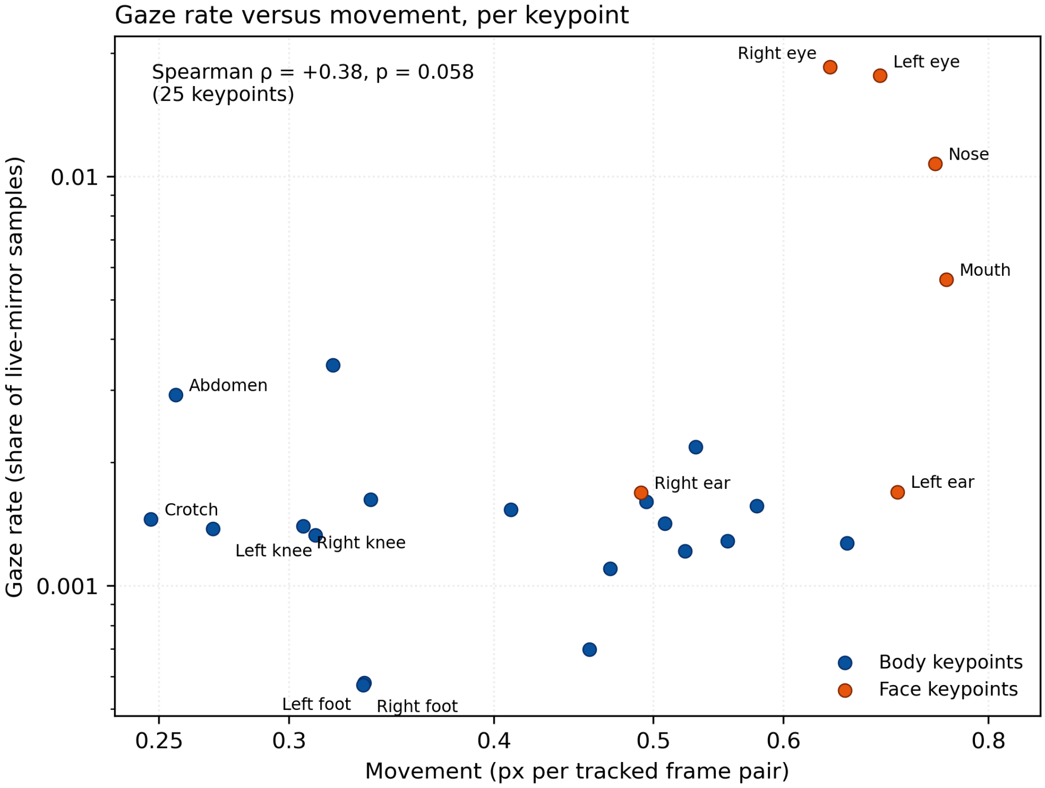


**Figure S2.** Gaze rate against movement for each of the 25 keypoints under the live mirror (log axes). Gaze rate is the share of live-mirror samples labeled with the keypoint, and movement is the path length in analysis pixels per tracked frame pair (1 px = 1.99 mm on the display). Orange dots are face keypoints and blue dots body keypoints. The annotation gives the Spearman correlation across all 25 keypoints. Keypoints differ in size and in how often they were tracked, so their gaze rates are not strictly comparable.

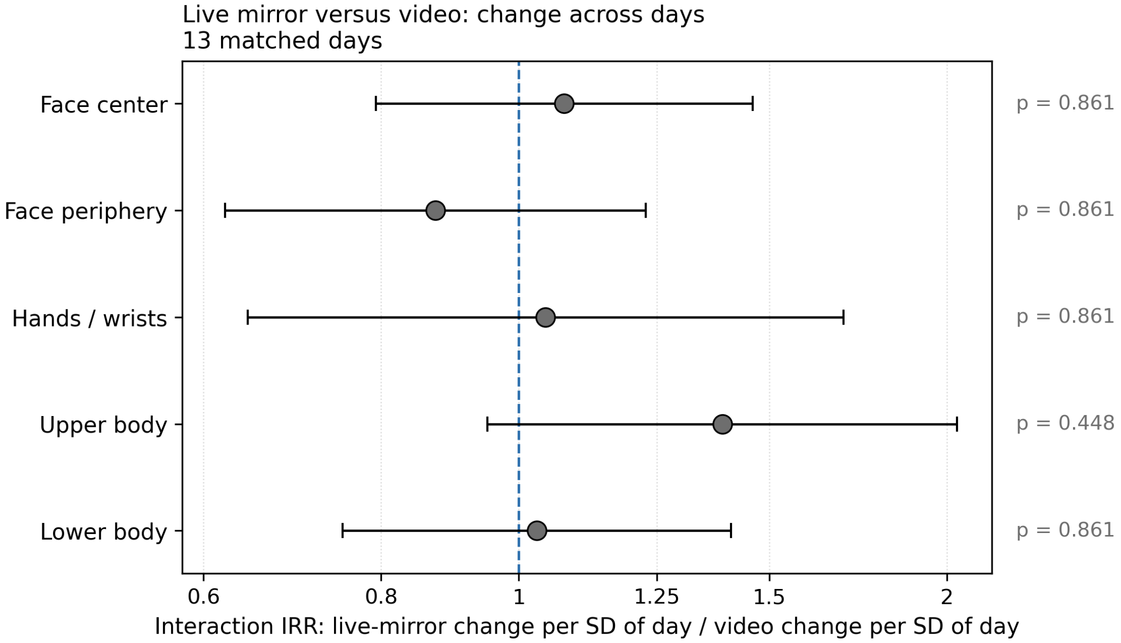


**Figure S3.** Trial-type-by-day interaction for each region, live mirror versus video (the same 13 days). Dots show the interaction incidence-rate ratio (rate change per SD of day under the live mirror divided by the change under video trials) and bars show 95% confidence intervals. The dashed line marks no difference. Gray dots mark regions that are not significant after FDR (here all five).

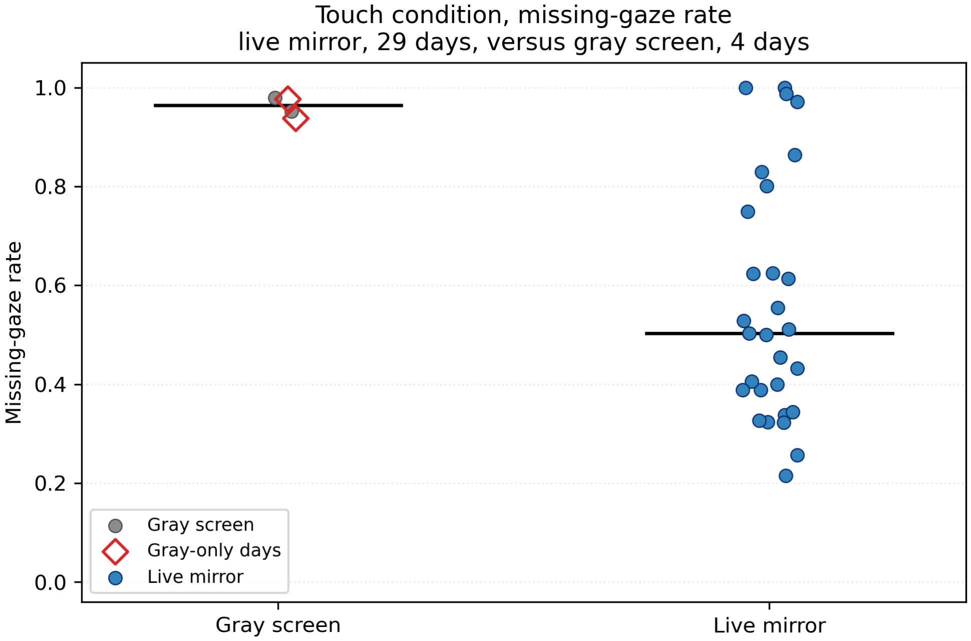


**Figure S4.** Missing-gaze rate in the touch condition, unpaired: each dot is one recording day (gray screen 4 days, live mirror 29 days) and black bars are medians. Open red diamonds mark the two gray-screen days without a live-mirror counterpart in the touch condition.

#### Statistics

The independent unit of inference was the recording day, a calendar date with one or more sessions. A live-mirror day is a day with at least one live-mirror trial in the no-touch condition (main text, Behavioral quantification). Multiple sessions on the same date were aggregated before testing. Session-level summaries were not used for primary claims.

Gaze-label counts were modeled with a negative binomial generalized linear model (GLM) and an exposure offset, yielding an incidence-rate ratio (IRR) for live mirror versus gray screen, or live mirror versus video, with 95% confidence intervals. The model is a trial-type contrast on the dates that contribute exposure to each arm, not a paired test. Benjamini-Hochberg false-discovery-rate correction ($\alpha = 0.05$; Benjamini and Hochberg, 1995) was applied across the five disjoint regions. That GLM is the primary gaze test. Because most days contribute to both trial types of a comparison, the five-region models were also fitted as conditional models on the paired days, which respect the pairing and allow for overdispersion. Every main conclusion was unchanged (main text, Results). An earlier check refitted the primary model with standard errors clustered by recording day (main text, Results). The confidence intervals of the IRRs do not account for autocorrelation between neighboring days, which the block permutation (below) addresses only for the trend tests. With one animal, inference extends to this animal's recording days only. The live-versus-gray model was also refitted on the 87 days with both live-mirror and gray-screen trials. Regions or keypoints with fewer than 120 counts in total, or with counts on fewer than two days, were not fitted, and a quasi-Poisson model (Poisson GLM with a Pearson scale factor) replaced the negative binomial when that fit did not converge.

Movement rates were compared with paired Wilcoxon signed-rank tests by day and BH-FDR across the five regions (or across keypoints in the keypoint-level tests). Path length is a continuous rate, not a count, so it was tested with this paired test rather than with the count model used for gaze. For Figure 6, the ratio of the median daily path length (live mirror / gray screen) of each region was given a 95% confidence interval by resampling the paired days with replacement (10,000 resamples). Trends of the touch-condition outcomes across touch-series days were tested with Spearman correlations, with BH-FDR across the two outcomes (missing-gaze rate and mean gaze-touch distance). The touch and no-touch conditions were compared on days with both, using a Wilcoxon signed-rank test on the same-day share of samples with no gaze detected (23 days). This is a single test and was not corrected. The same test was repeated on touch-session frames more than 1 s from any contact, with the same transition scrub in both conditions, and the trend of the daily difference was tested with a Spearman correlation. The repeat away from contact, the paired-day models and the block permutation were run after the main results were known.

Temporal analyses ordered days from oldest to newest (ordinal $t$). For each series we computed the Spearman correlation versus $t$ (a monotonic trend), with BH-FDR across the five regions for the region series and across the two outcomes for the touch series (above). To describe when change became detectable, days were pooled into consecutive 10-day blocks (a one-day remainder joined the last block, which therefore covers days 91–101), and each block was compared with the first block (days 1–10) by quasi-Poisson regression with a block factor and a log-exposure offset (t tests; BH-FDR across all 45 block contrasts, five regions by nine blocks, within each measure). Block means (pooled counts divided by pooled exposure) are plotted with 95% bootstrap confidence intervals over the days of each block (2,000 resamples). Because successive days are autocorrelated, the main trend tests were repeated with a block permutation: consecutive days were grouped into blocks (block length the cube root of n, rounded: 3 days for the 29-day touch series, 5 days for the 101-day series), the order of the blocks was shuffled 2,000 times, and the observed Spearman $\rho$ was compared with the shuffled values. Seven further analyses were added after the main results were known. They are exploratory, and none was corrected for multiple testing except where stated. (i) Gaze versus movement across keypoints: for each of the 25 keypoints, the gaze rate under the live mirror (gaze samples divided by labeled samples, summed over days) and the path length (summed distance divided by summed tracked adjacent pairs) were compared by Spearman correlation, with and without the six face keypoints, and the same correlation was computed within each day (days with at least eight keypoints having both values) and tested against zero with a Wilcoxon signed-rank test. (ii) Live mirror versus video across days: for each region, a negative binomial model with a log-exposure offset (quasi-Poisson if it did not converge) of count on trial type, day, and their interaction, with day the ordinal rank over the matched calendar (1–13), z-scored (1 SD = 3.7 matched days). The interaction IRR is the ratio of the rate change per SD of day under the live mirror to that under video trials, and BH-FDR was applied across the five regions. The same model was fitted to the share of samples with gaze detected. (iii) Region rates conditional on detected gaze: count divided by exposure minus no-gaze samples (counted after the same transition scrub as the exposure), per day, with the Spearman trend and block analysis as for the unconditional rates (BH-FDR across the five regions). (iv) The share of samples with gaze detected against day number (Spearman, uncorrected). (v) Live mirror versus video on the 13 matched days: the daily share of samples with gaze detected, and the share of gaze on the 25 keypoints that fell on the six face keypoints, each compared with a Wilcoxon signed-rank test. (vi) Movement across days: live-mirror path length per region against day number, with the Spearman correlation and block permutation used for the gaze trends. (vii) Live mirror versus video, lower body without the crotch, which the chair held in place, with the same model as the primary gaze test. Later still, eight checks were added, and these are also exploratory: the touch-condition trend without touch-series days 1–4, the share of detected touch gaze that fell within the target window, crotch path length as a measure of tracking jitter, ear-tracking rates and the face share without the ears, the trend of the face share in video trials across the 13 days, the ratio of displayed to live motion by region, the touch-condition missing-gaze trend split by head orientation estimated from the face keypoints (Supplementary results), and live-mirror gaze on live-mirror days 28–43, 44–59 and 60–75 (pooled rates of the three 16-day windows, compared by rate ratios with 95% bootstrap intervals over days, 2,000 resamples).
